# U4 snRNA 3’-stem-loop variants compromise RNA stability and lead to aberrant 3’-end formation

**DOI:** 10.64898/2026.12.21.772806

**Authors:** Antto J Norppa, Nelli Jalkanen, Marc Carrillo-Pz, Kalevi Trontti, Olli Pietiläinen, Helena Kilpinen, Mikko J Frilander

## Abstract

Small nuclear RNAs (snRNAs) are essential components of the spliceosome that have been linked to several human disorders, including neurodevelopmental disorders (NDDs). However, the functional consequences of genetic variation in snRNA genes remain incompletely understood. Here, we investigate the impact of genetic variation in the U4 snRNA 3′ stem-loop (3’ SL) on U4 snRNA biogenesis and stability. We identify a common *RNU4-1* polymorphism that disrupts U4 3′-end maturation, generating a stable 3′-extended snRNA that assembles into spliceosomal complexes. Further mutational analysis reveals that both disease-associated and benign 3′ SL variants in *RNU4-1* and *RNU4-2* commonly lead to two distinct but related molecular outcomes: impaired 3′-end maturation manifesting as 3’-extended U4 snRNA species, and 3’ end overtrimming that generates truncated U4 snRNA decay intermediates. Variants that destabilize the structure of the 3’ SL lead to dramatic reduction in steady-state U4 snRNA levels and are linked to recessive NDDs in the context of the *RNU4-2* gene. Our findings establish the U4 3′ SL as a determinant of accurate snRNA 3’-end formation and a structural barrier against exonuclease activities. Furthermore, we demonstrate that seemingly minor genetic alterations in snRNA genes can produce pronounced and diverse molecular phenotypes, highlighting the need for careful molecular assessment of candidate disease variants in snRNA genes.

## Introduction

Spliceosomal small nuclear RNAs (snRNAs) and their associated proteins form small nuclear ribonucleoproteins (snRNPs) that assemble into spliceosomes together with additional non-snRNP proteins. Prior to engaging in spliceosome assembly, all snRNAs must undergo a multi-step biogenesis pathway to form mature, functional snRNPs (Gruss et al., 2017). For the Sm-class spliceosomal snRNAs (U1, U2, U4, U5, U11, U12, U4atac), snRNP biogenesis includes three main phases: a pre-export nuclear phase, a cytoplasmic phase, and a post-import nuclear phase. Sm-class snRNAs are transcribed by RNA polymerase II, while transcription termination and initial 3’-end formation are mediated by the Integrator complex (Welsh & Gardini, 2023). Integrator cleavage produces precursor snRNAs carrying a short genomically encoded 3′ extension and a 7-methylguanosine cap. Following export to the cytoplasm, the *survival of motor neuron* (SMN) complex directs assembly of a ring of seven Sm proteins around the conserved Sm site on snRNAs (Faravelli et al., 2023), and the 5′ cap is hypermethylated to a 2,2,7-trimethylguanosine (TMG) cap. Further maturation takes place in the nucleus after reimport, and includes completion of 3’-end processing, installation of nucleotide modifications, and association with snRNP-specific proteins. The resulting mature snRNPs can further form higher-order snRNP–snRNP complexes before spliceosome assembly.

The progression of snRNAs through the biogenesis pathway is monitored by multiple layers of quality control where successful completion of a processing step generally licenses further maturation, while failure can trigger RNA decay. For example, in the cytoplasm, the assembly of Sm core is a prerequisite for cap hypermethylation (Mattaj, 1986; Plessel et al., 1994), while an Sm core and a TMG cap comprise together a nuclear import signal for nascent snRNPs (Fischer et al., 1993; Hamm et al., 1990). Upon reimport, the 3’-to-5’ exonuclease TOE1 trims the residual 3’ extension left by Integrator cleavage, and this process is also stimulated by an Sm core and a TMG cap (Lardelli et al., 2017; Ma et al., 2024). The 3′-end processing and modification status of an snRNA is critical in determining whether it progresses through biogenesis or undergoes decay, as multiple competing enzymatic activities act on these 3′ ends to dictate distinct RNA fates. In the nucleus, snRNA 3’-end oligoadenylation acts as a signal for nuclear exosome-mediated 3’-to-5’ decay, with the NEXT (Nuclear EXosome Targeting) complex acting as an adaptor for exosome recruitment (Lardelli & Lykke-Andersen, 2020). The NEXT–exosome-mediated decay signaled by oligo(A) is opposed by TOE1, which, in addition to trimming snRNA 3’ extensions, has a deadenylase activity that removes snRNA oligo(A) tails (Lardelli & Lykke-Andersen, 2020). In contrast, 3’-end monoadenylation can protect snRNAs from decay (Ocheltree et al., 2026). In the cytoplasm, TUT4/6-mediated snRNA 3’-end oligouridylation instead acts as a signal for snRNA decay, and both 3’-to-5’ decay and decapping followed by 5’-to-3’ decay pathways degrade snRNAs (Ma et al., 2026; Roithová et al., 2020; Shukla & Parker, 2014). These quality control pathways can be triggered by various cues, including defects in Integrator cleavage, Sm core assembly, or snRNP -specific protein binding, as well as structural aberrations (Ma et al., 2024, 2026; Norppa & Frilander, 2021; Roithová et al., 2020; Shukla & Parker, 2014).

Careful quality control of snRNP biogenesis may be necessitated by the complexity of the snRNP biogenesis pathway as well as the extreme heterogeneity of human snRNA genes. As a consequence of retrotransposon activity and genomic duplications, the human genome harbors ∼1700 spliceosomal snRNA gene loci spread across all chromosomes as multi-gene tandem arrays or single gene loci (Doucet et al., 2015; Ma et al., 2026; Mabin et al., 2021). In addition to genes coding for “canonical” snRNA sequences, the snRNA loci include divergent, but transcriptionally active paralogs expressing variant snRNAs, but also numerous bona fide pseudogenes, and many misannotated pseudogenes that are transcriptionally active (Greene et al., 2025; Ma et al., 2026; O’Reilly et al., 2013). Despite of the relatively high abundance of variant snRNAs in nascent RNA pool, most individual variant snRNAs show 1– 3 orders of magnitude lower abundance in the steady-state RNA pool (Ma et al., 2026; Mabin et al., 2021; Zhang et al., 2026), indicating that post-transcriptional quality control mechanisms rather than transcriptional activity limit their expression. A subset of variant snRNAs pass quality control, form mature snRNPs and are incorporated into spliceosomes, but are generally present at low levels compared to the canonical snRNA (Mabin et al., 2021).

In addition to divergence among paralogous snRNA gene copies, additional sequence variation in snRNA genes exists between individuals. While high levels of variation are tolerated in some snRNA loci, certain critical sequence elements in individual snRNA loci are largely invariant at the population level (Chen et al., 2024). However, relatively little is known about the contribution of individual sequence variation to the overall diversity of spliceosomal snRNAs expressed in human cells, or the impact of this variation on snRNA stability, biogenesis, and function. Detailed functional studies on snRNA gene variants have primarily focused on those linked to human genetic disorders. Since 2011, several rare disorders caused by mutations in minor spliceosome-specific snRNAs have been described (reviewed by Antonarakis, 2026; Norppa et al., 2025), and more recently, the spectrum of Mendelian disorders linked to snRNA genes has expanded to major spliceosome and the U5 snRNA shared between major and minor spliceosomes . Mutations in one of the two main U4 snRNA genes, *RNU4-2*, cause a prevalent dominant neurodevelopmental disorder (NDD), ReNU syndrome (Chen et al., 2024; Greene et al., 2025), autosomal dominant retinitis pigmentosa (adRP; Quinodoz et al., 2026), and recessive NDDs (De Jonghe et al., 2026; Rius et al., 2026). U4 snRNA enters the spliceosome as part of the U4/U6.U5 tri-snRNP complex, where it is extensively base paired with U6 snRNA, maintaining it in an inactive pre-catalytic conformation. Tri-snRNP association with the spliceosomal A complex, containing U1 and U2 snRNPs, leads to the formation of the pre-B complex. During spliceosome activation, the U6 snRNA first accepts the 5’ splice site from the U1 snRNA. The U4/U6 duplex is unwound and U4 snRNP released, launching a cascade of structural rearrangements culminating in the formation of the spliceosome catalytic core with U2 and U6 snRNAs base-paired with each other and with the pre-mRNA. The majority of ReNU variants cluster in the stem III and the T-loop/quasi-pseudoknot region of U4 snRNA, which is important for positioning of the U6 snRNA ACAGAGA sequence that accepts the 5’ splice site from U1 snRNA (Charenton et al., 2019), while adRP variants cluster in the U4/U6 three-way junction, a region important for interactions with U4/U6-associated proteins (Quinodoz et al., 2026). In contrast, recessive NDD-linked variants are distributed across several structural and functional elements of U4 snRNA: stem II, the 5’ stem-loop, the Sm site, and the 3′ stem-loop (3′ SL) (De Jonghe et al., 2026; Rius et al., 2026).

Here, by focusing on snRNA variants in the U4 3’ SL, we find that seemingly minor alterations of the 3’ SL can have strong effects on snRNA stability and 3’-end formation. Building on the identification of an *RNU4-1* variant associated with a 3′-extended U4 species in human induced pluripotent stem cells (iPSCs), we show that single-nucleotide variants in the 3′ stem-loop (SL) can compromise U4 snRNA 3′-end formation. Moreover, variants that sufficiently destabilize this stem-loop structure trigger a pronounced loss of U4 snRNA and the accumulation of 3′-truncated decay intermediates via a TOE1-dependent mechanism, mirroring previous observations for U12 snRNA (Norppa & Frilander, 2021). We further demonstrate that 3′-extended U4 species evade snRNP quality control, complete cytoplasmic maturation, and incorporate into spliceosomal complexes. Finally, we show that neurodevelopmental disorder (NDD)-associated *RNU4-2* variants at critical 3′ SL base pairs severely reduce steady-state U4 snRNA levels. Together, these findings establish a dual role for the U4 3′ SL in promoting accurate 3′-end formation and acting as an RNA stability element that protects the snRNA from decay.

## Materials and Methods

### Cell culture and transfection

iPSCs were cultured on Matrigel (Corning, 354234) coated 35mm cell culture dishes (Thermo Fisher Scientific, 150460) in E8 basal medium (Gibco, A15169-01). Post-thawing, cell culture medium was supplemented with Rock-inhibitor (Selleck, Y-27632). iPSCs were stored in an incubator at conditions +37 °C, 5 % CO2. iPSCs were frozen in KnockOut serum replacement (KOSR, Thermo-Scientific, 10820-010) with 10% DMSO (Sigma, D2650). iPSC lines were described and characterized in our recent study (Jalkanen et al., 2026)

HEK293 cells were cultured in DMEM supplemented with 10% FBS, 1% L-glutamine, and 1% Penicillin-Streptomycin at +37 °C, 5 % CO2. Plasmid transfections were carried out using Lipofectamine 2000 and siRNA transfections with Lipofectamine RNAiMAX (Invitrogen). For sequential siRNA and plasmid transfection experiments, cells were first reverse transfected with siRNA duplexes **(Supplementary Table 1)**, and 24 h later plasmid transfection was carried out. Cells were harvested 48 h after plasmid transfection in Trizol or RIPA buffer.

### iPSC sample preparation

iPSCs were collected for downstream applications first by washing with 1 ml of RT DPBS (Thermo Fisher Scientific, 14190144) to remove cell debris. 1 mL of +4 °C DPBS was added, and cells were detached carefully with a cell scraper (Thermo Fisher Scientific) and transferred to 1.5 mL Eppendorf tubes and placed on ice. The cell suspensions were centrifuged at 1000 g for 7 minutes in +4 °C, supernatant aspirated, and pellets flash frozen on dry ice before use.

### Sanger sequencing of *RNU4-1* and *RNU4-2*

Genomic DNA was extracted from iPSC lines according to manufacturer’s instructions using the NucleoSpin Tissue kit, Macherey Nagel, 740952.50. A 10 ul touchdown PCR reaction (76 °C →65 °C in 10 cycles, followed by 65 °C for 25 cycles) per line was set up using 500 bp primers (Sigma) for *RNU4-1* (forward: 5’ CCCAAAACCAAGCACCCCCACA 3’, reverse: 5’ TGGAGCCAAGTGAACAGAACCCT 3’) and sequenced using the reverse primer. *RNU4-2* (forward: 5’ GCTCACTCGCTGGCTGCATTTG 3’, reverse: 5’ TCGTATACACGGACACACGGGC 3’) was also amplified by PCR (65°, 35 cycles) and sequenced using the forward primer. PCR products were cleaned using ExoSAP-IT PCR Product Cleanup Reagent (Thermo Fisher Scientific, 78201) following the manufacturer’s instructions. The cleaned-up product was quantified using Nanodrop. For each sequencing reaction, 5 μl of cleaned PCR product at a concentration of 5 ng/μl was mixed with 5 μl of the sequencing primer (5 pmol/μl) prepared in nuclease-free water. Premixed samples (final volume ≥10 μl) were transferred into Eurofins Mix2Seq tubes, sealed with the provided caps and submitted for sequencing at Eurofins Genomics. Electropherograms were inspected manually, and sequences aligned to an Hg38 reference sequence using SnapGene viewer v.7.0.2, and the .fasta sequences were aligned to amplicon reference sequences GRCh38:12:120293032-120293516 (*RNU4-1*) and GRCh38:12:120291520-120291993 (*RNU4-2*) using NCBI BLAST with megablast algorithm and default parameters. Sanger sequencing electropherograms in **Supplementary Figure 1** and results described in **Supplementary Table 2**.

### Nuclear-cytoplasmic fractionation of iPSCs

Cytoplasmic and nuclear fractions (protocol adapted from Nabbi & Riabowol (2015)) were prepared from iPSCs for Northern blotting to investigate if the extended U4 in cases is present in the cytoplasm and/or nucleus and confirm if the defective U4 is incorporated into the U4/U6.U5 tri-snRNP complex, and thereby finally into the spliceosome. iPSCs were cultured in 35-mm dishes to 80% confluency, with approximately 10⁶ cells per dish. On the day of isolation, the culture medium was aspirated, and the cells were washed with ice-cold phosphate-buffered saline (PBS) supplemented with 10 µL/ml of Halt™ protease inhibitor cocktail (Thermo Fisher Scientific, #78429), and aspirated. The cell culture dish was placed on ice, and the cells were scraped off the dish using 1 mL of PBS. The cell suspension was transferred to a 1.5-mL microcentrifuge tube on ice and centrifuged for 10 sec at 10,000 rpm to pellet the cells. The supernatant was aspirated, and the pellet was resuspended in 900 µL of ice-cold PBS containing 0.1% IGEPAL-CA630 (Sigma-Aldrich, 56741) supplemented with 10 µL/ml of Halt™ protease inhibitor cocktail. The cell suspension was triturated five times on ice using a P1000 micropipette tip. The lysed cell suspension was centrifuged again for 10 sec at 10,000 rpm. 300-µL of the supernatant (containing approximately 25% of the total protein in the cytoplasmic fraction) was transferred to a new 1.5-mL microcentrifuge tube, boiled for 1 min, and placed on ice until storage at –20°C. The remaining supernatant was aspirated, and the pellet was resuspended in 1 mL of PBS containing 0.1% IGEPAL-CA630 supplemented with 10 µL/ml of Halt™ protease inhibitor cocktail. The sample was centrifuged for 10 sec at 10,000 rpm, the supernatant was discarded, and the sample was boiled for 1 min, and returned to ice prior to storage at -80°C. The pelleted nuclei appeared white, in contrast to the yellowish whole-cell pellets. RNA was extracted from nuclear pellets using Trizol. Cytoplasmic fractions deproteinized using proteinase K, followed by RNA extracted with phenol-chloroform-isoamyl alcohol (pH 4.8) and ethanol precipitation.

Alternatively, to prepare samples for Western blotting, Laemmli sample buffer was added to 1x final concentration to nuclear pellets and cytoplasmic fractions, followed by sonication (5 x 30 s, Bioruptor Twin, High setting). Nuclear and cytoplasmic fractions were analyzed by northern blotting using a U4 snRNA-specific probe, or by Western blotting using anti-Histone H3 and anti-GAPDH antibodies.

### Molecular cloning

A genomic fragment containing the *RNU4-1* gene was amplified using primers RNU4-1-F2 and RNU4-1-R2 and cloned into the BamHI and HindIII sites of the pUC19 vector. A 15-nt tag (ACCTACATGACCTAG) was added to the 5’ end of the *RNU4-1* gene by PCR. The 5’-tagged *RNU4-2* reporter construct (carrying the same tag sequences as *RNU4-1*) was created by Gibson assembly from two fragments using a pUC19 vector linearized by PCR with primers pUC19-Fwd and pUC19-Rev **(Supplementary Table 1)** and two PCR products amplified from HEK293 genomic DNA using oligos RNU4_Frag1_Fwd, RNU4_Frag1_Rev, RNU4_Frag2_Fwd and RNU4_Frag2_Rev. Various mutations were introduced into the *RNU4-1* and *RNU4-2* constructs by site-directed mutagenesis.

### RNase H cleavage assay

Total RNA (2.5 µg) from WT and 138G/A iPSCs was annealed to 1 pmol of U4-RNaseH-1 DNA oligo **(Supplementary Table 1)** in annealing buffer (50 mM Tris-HCl (pH 8.0), 75 mM KCl, 0.1 mM EDTA) in a thermocycler using the following program: 95°C 3 min, cool to 70°C at 0.5°C/s, 70°C 1 min, cool to 60°C at 0.5°C/s, 60°C for 1 min, cool to 50°C at 0.5°C/s, 50°C for 1 min, cool to 50°C at 0.5°C/s, 37°C for 1 min. After annealing, MgCl_2_ and DTT were added to 6 mM and 10 mM final concentrations, respectively, and RNase H digestion was carried out for 15 min at 37°C. RNA was purified by phenol:chloroform:isoamyl alcohol (pH 4.8) extraction and ethanol precipitation. RNA samples were analyzed by fluorescent northern blot with probes U4-27-47_FLAPX, U4-97-117_FLAPX, U4ext-LNA (*RNU4-1* extension) or U4-2-ext-LNA (*RNU4-2* extension) **(Supplementary Table 1).**

### Northern and western blotting

For northern blotting, typically 0.5–3 µg of RNA was resolved in a 7% urea–polyacrylamide gel and transferred onto Hybond-XL or Hybond-N+ membrane using an Owl VEP-3 blotting tank and crosslinked using the UVP CL-1000 Ultraviolet Crosslinker. Membranes were hybridized either with oligonucleotide probes labeled at the 5’ end with [^32^P]ATP using T4 polynucleotide kinase (Fig. 2A, 2B), or near-infrared fluorescent probes (all other figures).

For the latter, each non-labeled target-specific DNA oligonucleotide carried a common FLAP sequence (CCTCCTAAGTTTCGAGCTGGACTCAGTG) at the 3’ end (Tsanov et al., 2016), which was used to pre-anneal a fluorescently labeled aFLAP probe containing DY682 or DY782 fluorophores (Supplementary Table 1) in a thermocycler. Pre-hybridization and hybridization were carried out in a solution containing 6xSSC, 25 mM Na_2_HPO_4_/NaH_2_PO_4_ (pH 7.4), 0.5% SDS, 5× Denhardt’s solution, 150 μg/ml yeast RNA (Roche) at 50°C and 40°C, respectively. Membranes were washed at room temperature in 2× SSC, 0.1% SDS and 0.5× SSC, 0.1% SDS, 15 min each. Fluorescent blots and radioactive blots exposed on imaging plates were scanned using the Sapphire FL Biomolecular Imager (Azure Biosystems).

For western blotting, protein samples were resolved on an SDS-PAGE gel and transferred onto Protran Supported 0.45 NC membrane (Amersham) using a Bio-Rad Trans-Blot Cell tank. Following 1 h blocking in 5% milk/TBS-T, membranes were incubated for 1 h with primary antibodies and washed 3 x 5 min with TBS-T. After 1 h incubation with an HRP-conjugated secondary antibody, membranes were washed 5 × 5 min with TBS-T. Chemiluminescence detection was carried out using the ECL Prime (Amersham) reagent and a Bio-Rad Chemidoc imager. The following antibodies were used for western blotting: anti-Histone H3 (Cell Signaling Technology, 4499), anti-GAPDH (Proteintech, 60004), anti-TOE1 (Proteintech, 67829-1-Ig), anti-MTR4 (Proteintech,12719-2-AP), goat anti-mouse IgG HRP (Millipore, AP308P), donkey anti-rabbit IgG HRP (Amersham, NA934V).

### RNA immunoprecipitation

For RNA immunoprecipitation, iPSC or HEK293 cells were lysed in 20 mM HEPES, pH 7.4, 137 mM NaCl, 10% glycerol, 1% IGEPAL CA-630, 1× cOmplete protease inhibitor cocktail (Roche), 0.5 U/μl RiboLock and sonicated (5 x 30 s, Bioruptor Twin, High setting). After sonication, cell debris was removed by centrifugation (16,000 g, 15 min). Aliquots of the supernatant were incubated overnight with rotation at 4°C with 2 μg of the following antibodies: anti-V5 (Invitrogen, R960-25; used as a negative control antibody), anti-Sm (Invitrogen, MA5-13449), anti-PRPF4 (Sigma-Aldrich, HPA021794), anti-PRPF8 (Proteintech, 11171-1-AP), anti-SF3B1 (MBL Life Science, D221-3), anti-TOE1 (Proteintech, 67829-1-Ig). Antibody−antigen complexes were captured by 1 h incubation with Sera-Mag SpeedBeads Magnetic Protein A/G Particles (Cytiva). Beads were washed 5 times with 500 µl of lysis buffer. RNA was eluted from the beads by proteinase K digestion, extracted with phenol:chloroform:isoamyl alcohol (pH 4.8) and precipitated with ethanol. For the IP experiment in Fig. 2C, cells were lightly crosslinked with 0.2% paraformaldehyde in 1xPBS for 10 min at room temperature, followed by quenching with a 5-fold molar excess of Tris-HCl (pH 7.5), and centrifugation (500 g, 3 min) and two washes of the cell pellet with 1xPBS. Subsequent steps were carried out as above. For anti-TMG IP, 4 µg of Trizol-extracted total RNA from iPSCs was incubated with an anti-TMG antibody (a gift from Dr Cindy Will, MPI Göttingen) bound to Sera-Mag SpeedBeads in 20 mM HEPES (pH 7.4), 150 mM NaCl, 0.1% IGEPAL CA-630, 1 U/µl RiboLock overnight at 4°C. Washes and RNA extraction were carried out as described above.

### Sequencing of truncated U4 snRNAs

Anti-TMG IP was carried out as above using iPSC total RNA (10 µg). R2R DNA (10 pmol) and R2 RNA (10 pmol) oligos **(Supplementary Table 1)** were annealed in 10 mM Tris-HCl (pH 7.5), 50 mM NaCl, 1 mM EDTA by heating to 82°C for 2 min and cooling to 25°C at 0.1°C/s. RNA from anti-TMG IP was pre-incubated without dNTPs with 2 pmol of R2R DNA/RNA duplex and 200 U Induro RT in 1x Induro RT buffer at room temperature for 30 min. dNTPs were then added to 0.5 mM and template-switching reaction carried out at 55°C for 30 min. After incubation, 1 µl 5 M NaOH was added to the 20 µl reaction, followed by incubation at 95°C for 5 min, and neutralization with 1 µl 5 M HCl. cDNA was purified twice using MinElute Reaction Cleanup Kit (QIAGEN). R1R DNA oligo was preadenylated using 5’ DNA Adenylation Kit (NEB) according to the manufacturer’s instructions and ligated to the 3’ end of the cDNA using Thermostable 5′ App DNA/RNA Ligase (NEB). The reaction contained 1x NEBuffer 1, 5 mM MnCl_2_, 40 pmol ligase, and 40 pmol pre-adenylated R1R DNA oligo, and incubation was carried out at 65°C for 2 hours, followed by 90°C for 3 min. Ligation products were purified using MinElute Reaction Cleanup Kit. PCR was carried out using hU4-27-47-Fwd and P7 primers **(Supplementary Table 1)**. The U4-Δ3’SL PCR product was isolated from 3% MetaPhor gel, TOPO cloned and analyzed by Sanger sequencing.

## Results

### A single-nucleotide variant in *RNU4-1* leads to expression of a 3’-extended form of U4 snRNA

In a recent study (Jalkanen et al., 2026), while investigating snRNA levels in a panel of human induced pluripotent stem cell (iPSC) lines by northern blot, we observed a prominent longer form of U4 snRNA (U4-L). Given that the majority of cellular U4 snRNA is transcribed from two loci, *RNU4-1* and *RNU4-2*, we analyzed the sequences in these loci for candidate variants that might explain the relatively high-abundance snRNA species, which accounted for up to ∼40 % of total cellular U4 snRNA (Jalkanen et al., 2026). While no variants that correlated with the presence of the U4-L snRNA were found in *RNU4-2* (**Supplementary Fig. 1B**), sequencing of the nearby *RNU4-1* locus revealed a heterozygous n.138G>A variant (rs114484676, gnomAD allele frequency 1.83×10^-2^), which was present in all iPSC lines with U4-L snRNA and absent in all lines where U4-L snRNA was not detected **(Fig. 1A, Supplementary Fig. 1A)**. The 138G>A variant disrupts a C−G base pair closing a UACG tetraloop in the 3’ SL of U4 snRNA **(Fig. 1B)**. In the cryo-EM structure of the spliceosomal pre-B complex (Charenton et al., 2019), the 3’ SL closely interacts with the Sm protein ring, while the base of the stem-loop is contacted by the tri-snRNP-specific protein SART1 **(Fig. 1B)**.

**Figure 1.**
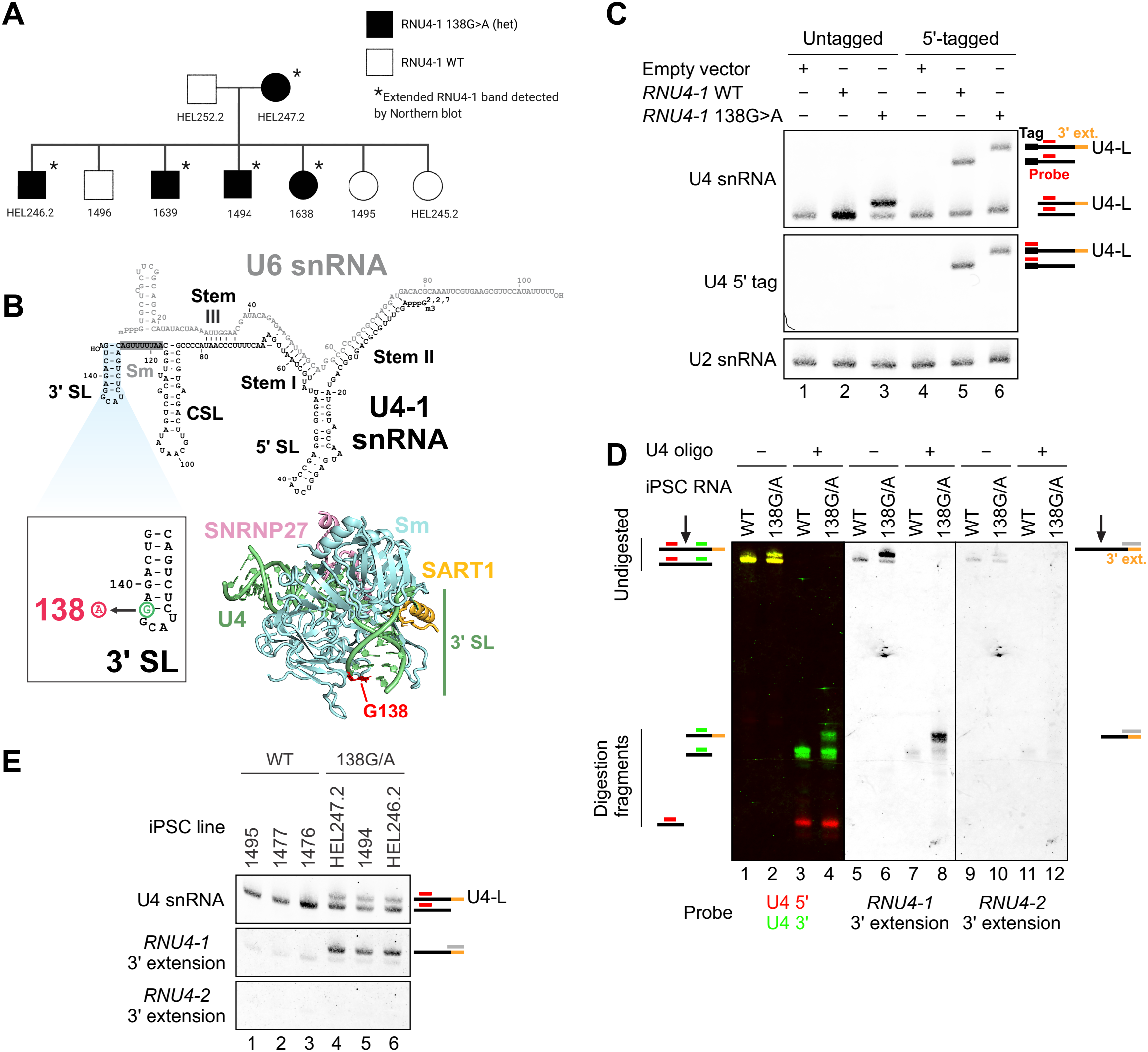
A single-nucleotide variant in the *RNU4-1* 3’ stem-loop leads to expression of a 3’-extended form of U4 snRNA. (A) Pedigree of a family from the Northern Finland Intellectual Disability cohort. Filled symbols indicate heterozygous variant carriers of *RNU4-1* n.138G>A and open symbols indicate non-carriers. iPSC line names are shown below the symbols. Asterisks mark individuals with the long U4 snRNA form (U4-L) detected by Northern blot (Jalkanen et al., 2026). (B) Location of the 138G>A variant in the secondary structure of the U4/U6 snRNA complex and in the cryo-EM structure of U4/U6.U5 tri-snRNP in the pre-B complex (Charenton et al., 2019). (C) Untagged and 5’-tagged *RNU4-1* reporter constructs were transfected into HEK293 cells and northern blotting carried out with U4 snRNA, U4 5’ tag and U2 snRNA probes. (D) RNase H cleavage assay using total RNA from WT iPSCs and iPSCs heterozygous for *RNU4-1* 138G>A. RNase H-mediated cleavage was carried out using a U4 snRNA-specific oligo, followed by northern blotting with a U4 snRNA probe binding to the 5’ or the 3’ fragment, or the junction between the genomic 3’ extension and the mature 3’ end of *RNU4-1* or *RNU4-2*. (E) Total RNA from three WT and three 138G/A iPSC lines was analyzed by northern blotting with a U4 snRNA probe or 3’ extension probes for *RNU4-1* or *RNU4-2*.

To investigate whether 138G>A underlies the formation of U4-L, we made a reporter construct containing the human *RNU4-1* gene with its native promoter and 3’-end processing elements **(Supplementary Fig. 2A)**. We transfected wild-type (WT) and 138G>A constructs into HEK293 cells and carried out northern blotting with a U4 snRNA-specific probe **(Fig. 1C, lanes 1−3)**. As expected, the *RNU4-1*-WT construct produced a band comigrating with endogenous U4 snRNA **(Fig. 1C, lane 2)**, showing that U4 snRNA expressed from the construct is correctly processed. In contrast, a slower-migrating band was observed upon expression of the *RNU4-1*-138G>A construct **(Fig. 1C, lane 3)**, recapitulating our previous observations with iPSCs. To enable specific detection of exogenously expressed U4 snRNA, we next modified the reporter by introducing a 15-nt sequence tag at the 5’ end of the *RNU4-1* gene. The tag was selected based on RNA secondary structure predictions to not interfere with U4 snRNA **(Supplementary Fig. 2B)** or U4/U6 complex structure **(Supplementary Fig. 2C).** Tagged U4 snRNA showed similar expression levels and behaved similarly to the endogenous snRNA in RNA immunoprecipitation (RIP) experiments **(Fig. 1C**, **Fig. 2)**. Transfection of Tag-*RNU4-1*-WT and Tag-*RNU4-1*-138G>A constructs into HEK293 cells revealed that the 138G>A variant leads to a quantitative switch to U4-L expression, with no expression of regular-length U4 snRNA detected from the reporter **(Fig. 1C, lanes 4−6)**.

**Figure 2.**
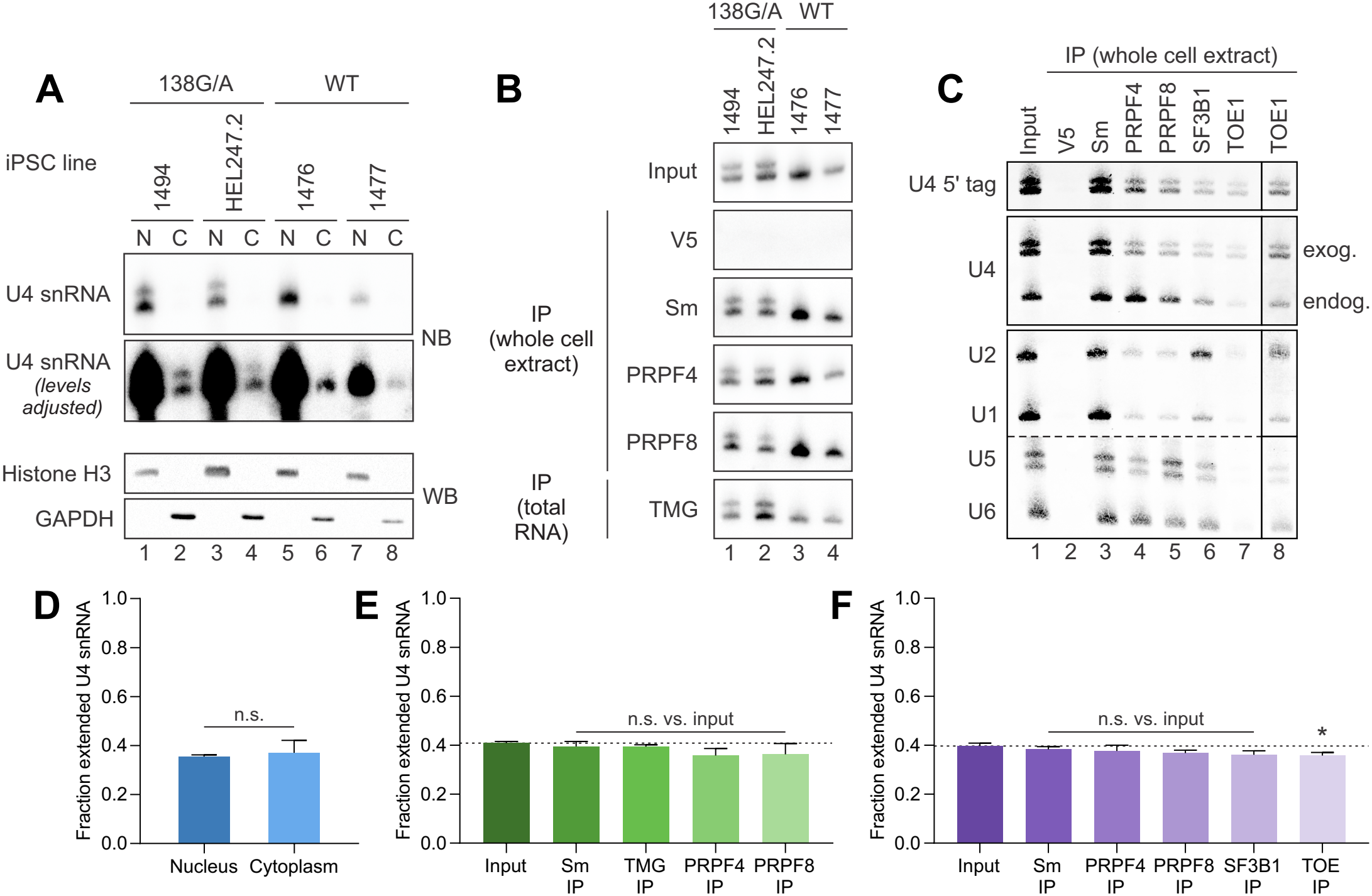
3’-extended U4 snRNAs are incorporated into snRNP complexes. (A) Nucleo-cytoplasmic fractionation of WT and U4 138G/A iPSCs. RNA samples from nuclear and cytoplasmic fractions were analyzed by northern blotting for U4 snRNA, and protein samples were analyzed by western blotting with anti-GAPDH and anti-histone H3 antibodies. (B) RNA immunoprecipitation in WT and *RNU4-1* 138G/A iPSCs. IP was carried out with the indicated antibodies using whole cell extracts or total RNA (for anti-TMG IP) from iPSCs. Input and IP samples were analyzed by northern blotting for U4 snRNA. (C) HEK293 cells were transfected with equal amounts of Tag-U4-WT and Tag-U4-138G>A constructs. IP was carried out with the indicated antibodies 48 h after transfection, and input and IP samples were analyzed by northern blotting with probes for U4 5’ tag or major spliceosomal snRNAs. (D) Quantification of northern blotting data from *A* showing fraction of extended U4 snRNA of total U4 snRNA in nuclear and cytoplasmic fractions. (E) Quantification of northern blotting data from B showing fraction of extended U4 of total U4 snRNA in input and IP samples (F) Quantification of northern blotting data from *C* showing fraction of extended Tag-U4 of total Tag-U4 snRNA in input and IP samples. Statistical significance was determined using a paired two-tailed *t*-test comparing nuclear and cytoplasmic fractions (Fig. 2D) or one-way ANOVA with Dunnet’s multiple comparisons test, comparing input to each IP (Fig. 2E, 2F). Statistical significance is indicated above each bar: n.s. not significant, * *p* < 0.05, ** *p* < 0.01, *** *p* < 0.001. Three WT and three 138G/A iPSC lines were used for iPSC fractionation and RIP experiments in 2D and 2E, while 2F is based on three independent transfections and RIP experiments.

As snRNAs are transcribed as 3’-extended precursors that are exonucleolytically trimmed to their mature length, we hypothesized that U4-L carries a 3’ extension. To test this possibility, we carried out an RNase H cleavage assay using total RNA from WT iPSCs and iPSCs heterozygous for 138G>A **(Fig. 1D)**. Cleavage of U4 snRNA with a specific DNA oligonucleotide and probing with a 5’ fragment-specific probe collapsed the U4 snRNA signal into a single band **(Fig. 1D, lanes 3−4, red channel)**, while using a 3’ fragment-specific probe still detected two bands **(Fig. 1D, lanes 3−4, green channel)**. Furthermore, a probe overlapping the junction between the genomically encoded 3’-extension of *RNU4-1* and the mature snRNA 3’-end sequence hybridized to the U4-L band **(Fig. 1D, lanes 6 and 8)**, while a similar probe for the divergent 3’-extension of *RNU4-2* did not **(Fig. 1D, lanes 10 and 12).** Similar results were obtained when we analyzed total RNA from three WT and three 138G>A iPSC lines **(Fig. 1E)**. Thus, U4-L is a U4 snRNA species expressed from the *RNU4-1* gene carrying a 3’-extension.

### Extended U4 snRNAs undergo snRNP biogenesis and enter spliceosomal complexes

Following transcription, snRNAs enter an snRNP biogenesis pathway featuring nuclear and cytoplasmic phases. To assess the cellular distribution of the 3’-extended U4 snRNA, we fractionated WT and 138G/A iPSCs into nuclear and cytoplasmic fractions **(Fig. 2A, 2D)**. Western blot for nuclear histone H3 and cytoplasmic GAPDH confirmed successful fractionation **(Fig 2A)**. The 3’-extended U4 snRNA was detected in both nuclear and cytoplasmic fractions and no significant difference in the fraction of extended to total U4 snRNA was observed between the two compartments **(Fig. 2D)**. To determine whether extended U4 snRNAs undergo cytoplasmic biogenesis steps and are incorporated into higher-order snRNP complexes following nuclear reimport, we carried out RNA immunoprecipitation (RIP) experiments in WT and 138G/A iPSCs **(Fig. 2B, 2E)**.

Alternatively, we co-transfected HEK293 cells with equal amounts of the Tag-*RNU4-1*-WT and Tag-*RNU4-1*-138G>A reporter constructs, followed by RIP **(Fig. 2C, 2F)**. The extended U4 snRNA was efficiently immunoprecipitated with an anti-Sm antibody from iPSC whole-cell extract and an anti-trimethylguanosine (anti-TMG) antibody from iPSC total RNA preparations **(Fig. 2B, 2C)**, showing that it has undergone Sm core assembly and cap trimethylation, which take place sequentially in the cytoplasm. The extended U4 snRNA was also detected in anti-PRPF4, anti-PRPF8, and anti-SF3B1 immunoprecipitates **(Fig. 2B, 2C)**. PRPF4 is a component of the U4/U6 di-snRNP, U4/U6.U5 tri-snRNP, and spliceosomal pre-B and B complexes, while the U5 snRNP protein PRPF8 associates with the tri-snRNP and spliceosomal complexes from B to ILS (intron lariat spliceosome). SF3B1 is a U2 snRNP protein that coincides with the U4 snRNA in the spliceosomal pre-B and B complexes. With the exception of a small decrease in fraction of extended U4 snRNA in TOE1 IP, no significant differences were observed between input and IP samples, suggesting no impairment of biogenesis steps **(Fig. 2E, 2F)**. Thus, despite carrying an untrimmed 3’ tail, the extended U4 snRNA progresses through the snRNP assembly pathway and enters spliceosomal complexes.

### U4 3’-SL variants commonly cause destabilization and expression of extended U4 snRNAs

To determine whether other allele variants in the U4 3’ SL lead to changes in snRNA levels and 3’-end formation, we selected a panel of 14 variants in the *RNU4-1* 3’ SL stem with gnomAD allele frequencies ranging from ∼10^-2^ to ∼10^-5^ **(Supplementary Table 3)**. These included both base pair-disrupting variants and variants predicted to maintain base pairing in the stem via C-to-U or A-to-G transitions resulting in U–G or G–U base pairs **(Fig. 3A)**. The variants were introduced into the Tag-*RNU4-1* reporter construct and transfected into HEK293 cells to evaluate their impact on U4 snRNA 3’-end formation and steady-state levels.

**Figure 3.**
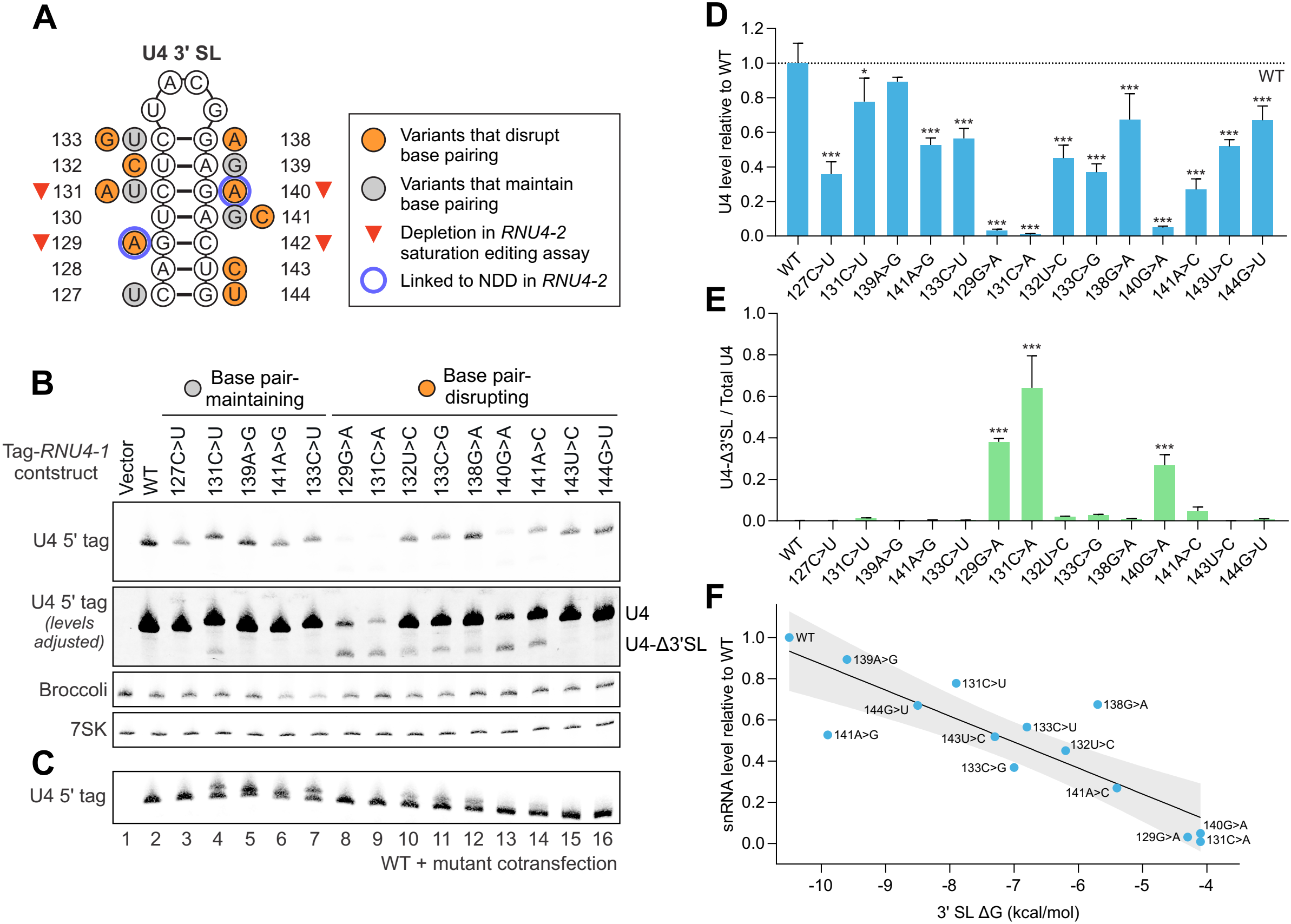
U4 snRNA 3’ stem-loop variants lead to reduced stability and formation of both extended and truncated U4 snRNAs. (A) Secondary structure of the U4 snRNA 3’ SL showing the *RNU4-1* gnomAD variants analyzed in *B*. Variants that disrupt base pairing are shown in orange and those that maintain base pairing in gray. Red triangles indicate positions showing significantly depleted variants in a saturation genome editing assay (De Jonghe et al., 2026). Positions with NDD-linked variants identified in the same study are also indicated. (B) HEK293 cells were transfected with an empty vector, or WT and 3’ SL-mutant Tag-*RNU4-1* constructs. An equal amount of a Broccoli RNA aptamer expression vector was included as a transfection control (Filonov et al., 2015). RNA was extracted 48 h after transfection and samples were analyzed by northern blotting with U4 5’ tag, Broccoli, and 7SK snRNA probes. Three independent transfections were carried out. (C) As in *B* but equal amounts of Tag-U4-WT construct were co-transfected with the indicated 3’ SL variant constructs. (D) Steady-state U4 snRNA levels of Tag-U4 3’ SL variants relative to Tag-U4 WT. Statistical significance was determined using one-way ANOVA with Dunnet’s multiple comparisons test, comparing each variant to WT. Statistically significant comparisons are indicated by stars: * *p* < 0.05, ** *p* < 0.01, *** *p* < 0.001. (E) Fraction of truncated U4 snRNA (U4Δ3’ SL) of total Tag-U4 snRNA in Tag-U4 3 ’SL variants. (F) Correlation of Tag-U4 snRNA levels with predicted Gibbs free energy (ΔG) of the analyzed U4 3’ SL variants. ΔG values were determined by the RNA2DMut tool (Moss, 2018). Linear regression with 95% confidence band shown in gray.

The majority of both base pair-disrupting and base pair-maintaining variants in the 3’ SL stem resulted in reduced steady-state Tag-U4 snRNA levels relative to Tag-U4-WT **(Fig. 3B, 3D)**, suggesting that even minor perturbations of 3’SL are poorly tolerated. In particular, base pair-disrupting variants in the 129, 131 and 140 positions resulted in a dramatic reduction of Tag-U4 snRNA expression levels **(Fig. 3B, lanes 8, 9, 13**, and **Fig. 3D)**, each variant showing <5% Tag-U4 snRNA levels relative to WT. snRNA levels of the analyzed gnomAD variants showed a significant negative correlation (Pearson *r* = -0.86, *p* = 7.8x10^-5^) with predicted 3’ SL Gibbs free energy (ΔG) (Moss, 2018), suggesting a link between U4 3’ SL structural stability and the overall stability of the snRNA **(Fig. 3F)**.

Concomitantly with reduced snRNA levels, we observed an appearance of a truncated form of U4 snRNA that was most abundant with variants showing the lowest U4 snRNA steady-state levels, accounting for up to ∼60% of total U4 snRNA **(Fig. 3B, 3D, 3E)**. The truncated form, designated U4-Δ3’SL, showed a 12−13 nucleotide deletion in the 3’ end, resulting in an snRNA missing the 3’ stem and the UACG tetraloop of the 3’ SL, essentially eliminating the 3’ SL **(Supplementary Fig. 3)**. This suggests that the truncated form may be an intermediate product of U4 snRNA decay similar to those observed for U12 snRNA (Norppa & Frilander, 2021). Finally, similar to 138G>A, several variants resulted in expression of extended U4 snRNA species, as visualized by cotransfection of WT and mutant Tag-*RNU4-1* reporters into HEK293 cells **(Fig. 3C)**. In conclusion, individual sequence variation in *RNU4-1* 3’ SL impacts on snRNA levels and 3’-end formation and gives rise to both extended and truncated U4 snRNA species.

### TOE1 generates truncated U4 snRNAs

Our previous study (Norppa & Frilander 2021) showed that a U12 snRNA 3’ SL mutant is degraded through a pathway involving sequential action of TOE1 and the NEXT–exosome complex. In that study, TOE1 “overtrimming” generates 3’-truncated U12 snRNA decay intermediates lacking a large part of the 3’ SL similar to the truncated U4 snRNAs. To test whether the same pathway targets unstable U4 3′ SL variants, we depleted MTR4 (an RNA helicase associated with the NEXT–exosome complex), TOE1, or both proteins in HEK293 cells expressing tagged RNU4-1 reporter constructs. 24 h after siRNA transfection, cells were transfected with reporter constructs containing either Tag-*RNU4-1*-WT or the highly destabilizing Tag-*RNU4-1*-131C>A, and Tag-*RNU4-1*-140G>A variants (Fig. 3B, D). Cells were harvested after a further 48 h incubation, and Western blotting confirmed efficient depletion of MTR4 and TOE1 72 h after siRNA transfection **(Fig. 4A)**.

**Figure 4.**
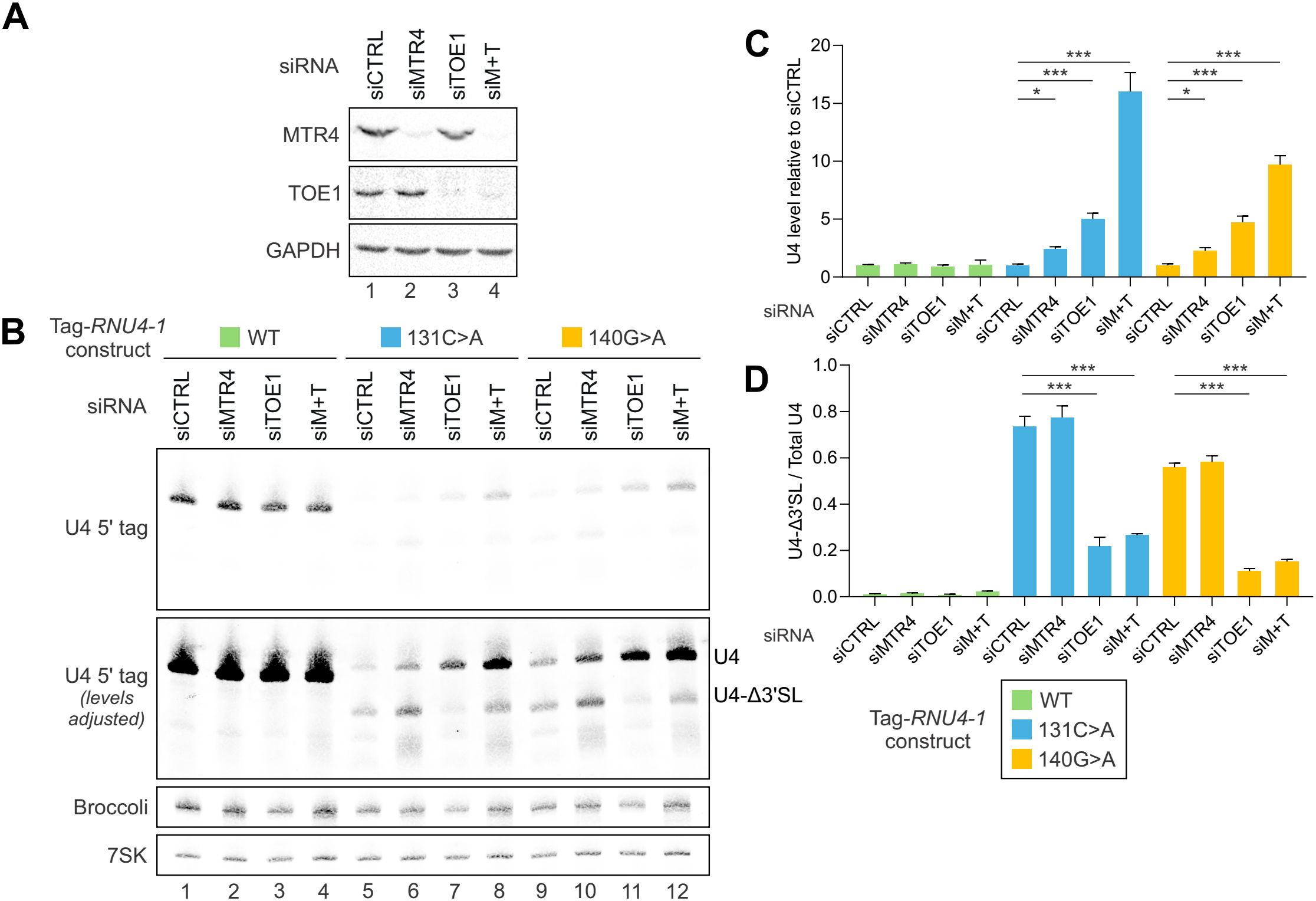
TOE1 and NEXT−exosome act on U4 snRNAs with 3’ SL variants. (A) Western blot showing efficient knockdown of MTR4 and TOE1. (B) HEK293 cells were transfected with a non-targeting control siRNA (siCTRL), MTR4 siRNA (siMTR4), TOE1 siRNA (siTOE1), or both MTR4 and TOE1 siRNAs (siM+T), followed by transfection of WT, 131C>A, or 140G>A *RNU4-1* reporter constructs. Northern blot with U4 5’ tag, Broccoli and 7SK probes. Three independent transfections were carried out. (C) Quantification of *B* showing steady-state U4 snRNA levels relative to siCTRL. (E) Quantification of *B* showing fraction of truncated Tag-U4 snRNA (U4Δ3’ SL) of total Tag-U4 snRNA. Statistically significant results from one-way ANOVA with Dunnet’s multiple comparisons test comparing siCTRL to other siRNA treatments are indicated by stars as in Fig. 3.

Compared to a non-targeting control siRNA (siCTRL), depletion of either MTR4 or TOE1 significantly increased the levels of both 3’ SL-mutant U4 snRNAs (Fig. 4B, 4C). MTR4 depletion increased Tag-U4-131C>A and Tag-U4-140G>A levels by 2.4-fold and 2.3-fold respectively, whereas TOE1 depletion increased their levels by 5.0-fold and 4.7-fold, respectively. Combined depletion of MTR4 and TOE1 produced greater stabilization, increasing Tag-U4-131C>A levels by 16-fold and Tag-U4-140G>A levels by 9.7-fold **(Fig. 4B, C)**. In contrast, none of the knockdowns significantly altered Tag-U4-WT levels.

MTR4 and TOE1 depletions showed opposing effects on the truncated U4-Δ3′SL species. MTR4 depletion increased U4-Δ3′SL levels by 2.5-fold for 131C>A (*p* = 1.1x10^-5^) and 2.1-fold for 140G>A (*p* = 4.3x10^-8^). Thus, MTR4 depletion showed similar effects on the levels of full-length and truncated U4 snRNAs. Conversely, TOE1 depletion reduced U4-Δ3′SL levels by 2.3-fold for 131C>A (*p* = 0.013) and 2.5-fold for 140G>A (*p* = 2.2x10^-4^). Knockdown of MTR4 showed no significant change in the fraction of U4-Δ3’SL of total Tag-U4 snRNA compared to siCTRL, reflecting equal stabilization of full-length and truncated snRNAs, while siTOE1 and double knockdowns showed significantly decreased fraction of U4-Δ3’SL compared to siCTRL **(Fig. 4D)**. These results suggest that similar to U12 snRNA (Norppa & Frilander, 2021), TOE1 plays a role in the formation of truncated U4 snRNAs, while the NEXT–exosome complex targets both full-length and truncated 3’ SL-mutant U4 snRNAs.

### *RNU4-2* 3’ SL mutations linked to recessive NDDs compromise U4 snRNA stability

In our analysis of *RNU4-1* 3’ SL variants, variants in the 129, 131 and 140 positions had a particularly dramatic effect on U4 snRNA steady-state levels. This result is consistent with a recent study (De Jonghe et al., 2026) that performed a gene-wide saturation genome editing (SGE) analysis for *RNU4-2*. In the 3’ SL of *RNU4-2*, which is identical to that of *RNU4-1*, several variants at the 129/142 and 131/140 base pairs showed significant depletion (low function score) in the SGE assay **(Fig. 3A)**, indicating importance for cell fitness.

Furthermore, mutations at positions 129 and 140 were linked to recessive NDDs (De Jonghe et al., 2026; Rius et al., 2026). To determine the effect of variants at these critical 3’ SL base pairs on U4 snRNA levels in the *RNU4-2* context, we created a Tag-*RNU4-2* reporter construct analogous to the Tag-*RNU4-1* construct **(Supplementary Fig. 2)**. Using this reporter, we analyzed the two NDD-linked 3’ SL variants (129G>A and 140G>A), and two other variants significantly depleted in the SGE assay (131C>A and 142C>G) but not currently linked to human disorders. 129G>A and 140G>A have gnomAD allele frequencies of ∼10^-5^ **(Supplementary Table 3)**. While 131C>A is not present in gnomAD, other variants at this position have allele frequencies in the range of 10^-4^ to 10^-5^. In contrast, no variants at position 142 are found in gnomAD.

Consistent with our *RNU4-1* experiments, all four *RNU4-2* variants reduced steady-state U4 snRNA levels to <10% of Tag-U4-WT levels **(Fig. 5A, 5B)**. Up to 60% of the residual U4 snRNA was in truncated form **(Fig. 5C)** and truncated U4 snRNA levels were negatively correlated with full-length U4 snRNA levels **(Fig. 5B, 5C).** Furthermore, the main U4 snRNA band showed slower mobility compared to the WT U4 snRNA band with all four mutants **(Fig. 5A).**

**Figure 5.**
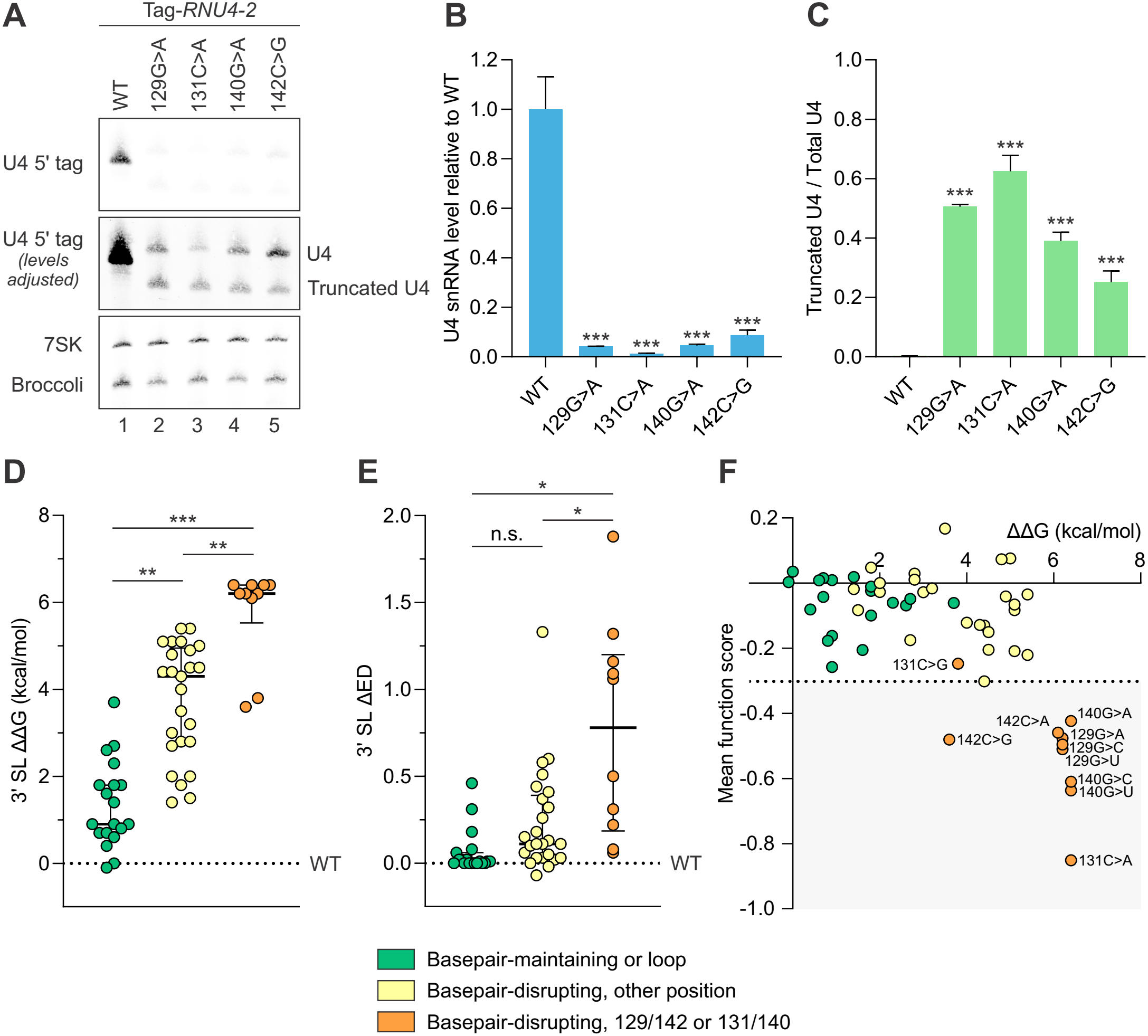
Structure-destabilizing variants at critical *RNU4-2* 3’ SL base pairs lead to reduced U4 snRNA steady-state levels. (A) HEK293 cells were transfected with WT, 129G>A, 131C>A, and 142C>G *RNU4-2* reporter constructs, and total RNA was analyzed by northern blot with U4 5’ tag, Broccoli and 7SK probes. (B) Quantification of *A* showing steady-state U4 snRNA levels relative to WT *RNU4-2* reporter transfection. (C) Quantification of *A* showing fraction of truncated Tag-U4 snRNA of total Tag-U4 snRNA. (D) Predicted Gibbs free energy change (ΔΔG) (Moss, 2018) for base pair-maintaining or loop variants (green), base pair-disrupting variants at base pairs other than 129/142 and 131/140 (yellow), and base pair-disrupting variants at the 129/142 and 131/140 base pairs (orange). Dotted horizontal line marks the value for WT. Horizontal bar indicates median and whiskers indicate interquartile range. (E) Predicted ensemble diversity change (ΔED) values (Moss, 2018) for the variant groups described in *D*. Dotted horizontal line marks the value for WT. (F) Scatter plot of mean function score as a function of ΔΔG with variant groups colored as in *D*−*E*. Dotted horizontal line marks the function score threshold of −0.302 defined in (De Jonghe et al., 2026). Variants below this score were considered significantly depleted in the SGE assay. One-way ANOVA with Dunnet’s multiple comparisons test was used for statistical testing in 5B and 5C, comparing WT to variants, while group differences in 5D and 5E were assessed by Kruskal-Wallis test followed by Dunn’s test with Holm correction.

The dramatic drop in steady-state U4 snRNA levels with 129/142 and 131/140 variants may result from particularly strong effects on the structure of the 3’ SL. To assess the impact of variants in the 3’ SL on its thermodynamic stability and conformational heterogeneity, we predicted the changes in Gibbs free energy change (ΔΔG) and ensemble diversity (ΔED) (Moss, 2018), respectively, relative to WT for all possible 3’ SL single-nucleotide variants **(Fig. 5D, 5E, Supplementary Table 3)**. ΔΔG and ΔED were compared between three groups: A) base pair-maintaining or loop variants, B) base pair-disrupting variants at positions other than 129/142 and 131/140, and C) base pair-disrupting variants at the critical 129/142 and 131/140 base pairs. Group C variants (orange in Fig. 5D−F) showed a significantly higher ΔΔG than group A (*p* = 2.1 × 10⁻⁵; green in Fig. 5D−F) and group B variants (*p* = 0.015; yellow in Fig. 5D-F) **(Fig. 5D)**. Although more variable, ΔED was also significantly higher for group C variants compared to group A and group B (A vs C, *p* = 0.035, B vs C, *p* = 0.035) **(Fig. 5E)**. Function scores from the *RNU4-2* SGE assay (De Jonghe et al., 2026), which measure variant impact on cell fitness, were similar for group A and B variants but significantly lower for group C variants (A vs C, *p* = 0.0053, B vs C, *p* = 8.8×10^⁻6^). Plotting mean function score against ΔΔG showed a sharp drop in function score at ΔΔG of ∼6 kcal/mol, with all but two 129/142 and 131/140 base pair-disrupting variants clustering as a distinct low function score, high ΔΔG group **(Fig. 5F)**. Taken together, this data suggests that the extraordinarily strong effects of 129/142 and 131/140 variants on U4 snRNA steady-state levels are linked to loss of 3’ SL structural stability and the protective effect of the terminal stem-loop.

Since 3’-SL variants commonly impair U4 snRNA 3’ end formation and stability, we asked how frequent such variants are in the population and whether they are associated with disease. We queried the 14 *RNU4-1* 3’-SL SNVs in the 3’-SL in gnomAD v.4.1.2, AllOfUs, ClinVar, Open Targets and the NHGRI-EBI GWAS Catalog (accessed July 2026) using corresponding genomic coordinates and rsIDs where available (results summarised in **Supplementary Table 4**). Most SNVs were rare (gnomAD grpmax filtering allele frequency 1.3×10⁻⁵ to 0.060; 12/14 SNVs below 0.01). The n.138G>A variant had an allele frequency of 0.018 in gnomAD v4.1.2 (2,781/152,220 alleles; 41 homozygotes), with higher frequency in the Finnish population (0.055; 585/10,598 alleles; 19 homozygotes). In All of Us, the allele frequency was 0.017 (221 homozygotes). None of the SNVs was listed in ClinVar or returned a result in the GWAS Catalog. In Open Targets, n.138G>A overlapped a GWAS credible set for mean sphered corpuscular volume, but the locus-to-gene score pointed to the nearby gene *SIRT4*, not *RNU4-1*, and n.127C>U overlapped a molecular QTL credible set in B cells. These results indicate that in contrast to *RNU4-2*, where 3’-SL variants are associated with NDDs, *RNU4-1* 3’-SL variants have no reported disease associations to date in the resources examined, although power and variant coverage are limited for rare variants in small non-coding genes.

## Discussion

In the present study, we show that an intact 3’ stem-loop structure is required for accurate U4 snRNA 3’ end formation and RNA stability. Starting with the observation of an extended form of U4 snRNA in human iPSCs (Jalkanen et al., 2026), we link a benign single-nucleotide variant in the *RNU4-1* locus to a defect in U4 snRNA 3’-end formation. We further show that both benign functional polymorphisms with no disease association and disease-associated U4 snRNA 3’-SL variants commonly impact on 3’ end formation and snRNA stability, undergoing degradation through a pathway that generates 3’-truncated U4 snRNAs. Particularly at two critical 3’-SL base-pairs, base pair-disrupting variants associated with reduced cell fitness and recessive NDDs in the *RNU4-2* locus cause a dramatic reduction in U4 snRNA levels.

Our observation of both 3’-extended and 3’-truncated forms of U4 snRNA with 3’ SL variants suggests that disruption of the U4 3′ SL causes two distinct but related molecular defects at the snRNA 3’ end: impaired 3’-end maturation, and destructive overtrimming followed by decay. The 3’-extended form of U4 snRNA was observed even with relatively stable variants (e.g. 131C>U, 133C>U, 138G>A) that show moderate changes in thermodynamic stability of the 3’ SL (ΔΔG). In contrast, highly unstable variants, which also showed strongly positive 3’ SL ΔΔG, accumulated substantial amounts of 3′-truncated U4, whereas more stable variants produced little to no detectable truncated U4 snRNA. Thus, generation of truncated U4 snRNAs appears to be associated with loss of 3’ SL stability, while structurally less destabilizing alterations are sufficient to induce the 3’-end maturation defect.

Persistence of a stable 3’ extension in 138G>A and other 3’ SL variants suggests that an intact 3’ SL is required for accurate U4 snRNA 3’ end formation. The short length of the 3’ extension is more consistent with a defect in TOE1 trimming rather than failure of Integrator cleavage. The Integrator complex cleaves precursor snRNAs at a site upstream of the 3’ box element. In *RNU4-1*/*RNU4-2*, the 3’ box starts at position +12/+11 downstream of the mature 3’ end (James Faresse et al., 2012). In contrast, depletion of Integrator subunits or mutating the snRNA 3’ box sequence causes heterogeneous transcriptional readthrough extending hundreds of nucleotides to several kilobases downstream of the snRNA gene body (Davidson et al., 2020; Ma et al., 2026). While extended U4 snRNAs were detected in TOE1 immunoprecipitates, it is unclear whether they undergo any processing by TOE1. Our results show that extended U4 snRNAs carry an Sm ring and a TMG cap, features that promote TOE1-mediated 3’ trimming, arguing against an upstream processing defect as the cause of the aberrant 3’ end processing. Instead, an altered 3’ SL structure could impair the recognition of the 3’ extension by TOE 1 or the endpoint specification of 3′ trimming. Strikingly, 3’ SL variants induced a quantitative switch to the 3’-extended form, indicating that the normal processing is essentially disabled for 3’ SL variants. A recent structural and chemical biology study used a small molecule to stabilize a TOE1–U1 snRNP complex, enabling the capture of a normally transient interaction between TOE1 and the Sm ring (Li et al., 2026). Considering that the U4 3’ SL engages in extensive interactions with the Sm ring, our results are consistent with a model where 3’ SL mutations alter the conformation of the TOE1 binding site, impairing the transient TOE1–Sm interaction. Consequently, a 3’ tail generated by Integrator cleavage remains on the snRNA. Our results also indicate that 3’-end maturation is not an absolute prerequisite for downstream U4 snRNP, U4/U6 di-snRNP, or U4/U6.U5 assembly. Rather, provided that they evade RNA decay, variant U4 snRNAs can retain a 3′ extension while progressing through the snRNP biogenesis pathway and enter spliceosomal complexes.

The formation of truncated U4 snRNAs likely reflects the loss of 3’ end protection afforded by the 3’ SL in the more structurally disruptive variants. Destabilization of the 3’ SL could permit TOE1 trimming to continue beyond the mature U4 3’-terminus and into the U4 snRNA body until it encounters the Sm ring and stalls (overtrimming), or provide access for another exonuclease activity. Consistent with the former, TOE1 knockdown led to a significant reduction in truncated U4 snRNA levels, suggesting that TOE1 itself plays a role in their formation. We have previously reported that TOE1-mediated overtrimming generates truncated U12 snRNAs (Norppa & Frilander, 2021). This process occurs at very low level for wild-type U12 snRNA, but at significantly higher levels with 3’ SL variants including a 84C>U mutation at the base of the 3’ SL causing early-onset cerebellar ataxia. Contrasting with the present study, no formation of 3’-extended snRNAs was observed with U12 snRNA 3’SL variants, suggesting differential requirements of the 3’ SLs for 3’-end formation. Additionally, snRNA overtrimming has been observed upon TOE1 overexpression, and when TOE1 binding to snRNPs is chemically stabilized using a small molecule TOE1 ligand (Li et al., 2026).

While our initial analyses focused on *RNU4-1*, our results show similar molecular defects in the context of *RNU4-2* and offer insights into the mechanisms of recessive *RNU4-2*-linked NDDs with 3’ SL mutations. Using our reporter assay, we show that the NDD-linked mutations 129G>A and 140G>A lead to >90% reduction in steady-state U4 snRNA levels. *RNU4-2* 140G>A was reported in homozygous form in NDD cases, while cases with mutations at position 129 are compound heterozygous with a mutation in the U4 5’ stem-loop in the second allele (n.[129G>A]; [46G>A], n.[129G>C];[23G>A]) (De Jonghe et al., 2026; Rius et al., 2026). Interestingly, Rius et al. (2026) reported reduced *RNU4-2* levels in three individuals with biallelic *RNU4-2* mutations with concomitant upregulation of *RNU4-1*, suggesting a potential compensatory mechanism. The analyzed individuals with biallelic variants in *RNU4-2* were compound heterozygous for a 5’ SL mutation and a two-nucleotide deletion at the base of the 3’ SL (n.[50G>A];[127_128del]), homozygous for an Sm site mutation (n.[119A>G] [119A>G]), or compound heterozygous for two 5’ stem-loop mutations (n.[42C>G];[44A>T]). Thus, reduction in U4 snRNA levels is likely to contribute to U4 loss-of-function in NDD cases with biallelic *RNU4-2* variants, possibly in combination with additional defects in tri-snRNP formation in analogy to individuals with U4atac snRNA 5’ stem-loop variants (Jafarifar et al., 2014).

Taken together, our study suggests that seemingly benign variants outside of well-established functional elements, such as those involved in snRNA–snRNA, snRNA–protein or splice site interactions, may have an unexpectedly strong impact on snRNA processing and/or stability. Our findings identify the U4 3′ SL as both a contributor to accurate 3’-end formation and a structural barrier that protects the snRNA from decay. More broadly, they support the key role of post-transcriptional quality control mechanisms (Ma et al., 2026) in determining whether genetic snRNA variants are eliminated or allowed to contribute to the functional spliceosomal snRNA pool. Thus, accurate molecular interpretation of snRNA variants necessitates consideration of whether the variant snRNA escapes quality control, can form snRNPs and get incorporated into spliceosomes, and finally how the variant contributes to the splicing reaction itself. Finally, our findings urge caution when interpreting molecular phenotypes in cellular and organismal models of snRNA disorders, as well as when evaluating the pathogenicity of candidate disease variants. As shown here, common functional polymorphisms lacking direct disease associations can markedly alter snRNA maturation, generate aberrant snRNA species, and substantially reduce steady-state snRNA levels. Conversely, it is conceivable that such polymorphisms, although subclinical on their own, may act as genetic modifiers that influence the penetrance or severity of human diseases, particularly spliceopathies.

## Acknowledgements

We thank the members of the Frilander lab for suggestions during the work and Marja-Leena Peltonen for technical assistance. The authors acknowledge funding from Research Council of Finland (#341477 to MJF and #338835 to HK), Sigrid Jusélius Foundation (MJF, OP, HK), Helsinki Institute of Life Science, University of Helsinki (HK), Jane and Aatos Erkko Foundation (OP), Päivikki and Sakari Sohlberg Foundation (OP), Jenny and Antti Wihuri Foundation (OP), Instrumentarium Research Foundation (OP) and Jalmari and Rauha Ahokas Foundation (OP).

## Author contributions

Conceptualization: AJN, MJF, HK, OP, KT, NJ

Methodology: AJN, NJ, MJF

Experimental work: AJN, NJ, MCP

Writing – original draft: AJN

Writing – review & editing: All authors

Supervision: MJF, OP, HK

Project administration: MJF, OP, HK

Funding acquisition: MJF, HK, OP

