## Supplementary Figure 1 for "U4 snRNA 3’-stem-loop variants compromise RNA stability and lead to aberrant 3’-end formation"

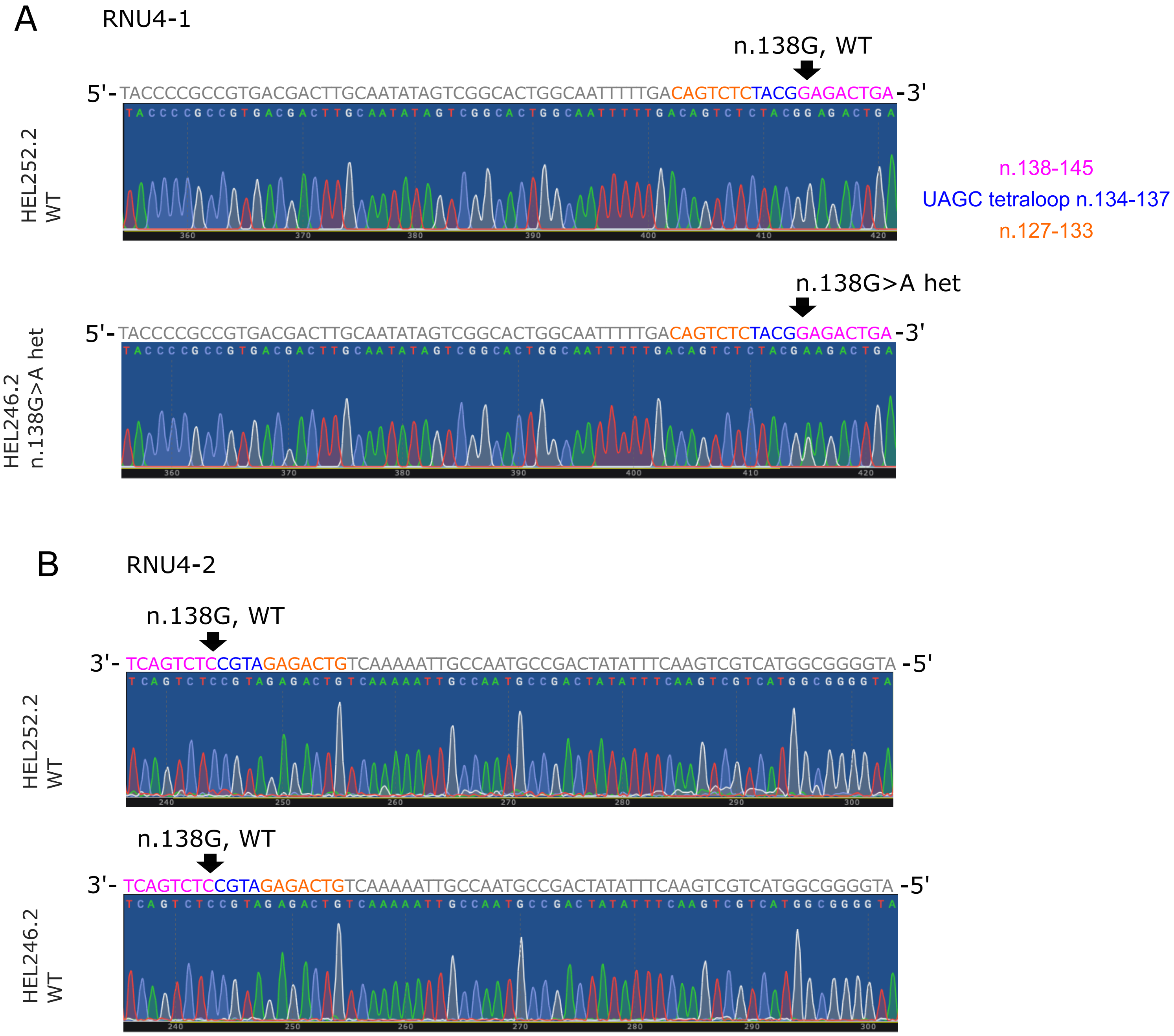


**Supplementary Figure 1**: **Sanger sequencing of the 3' regions of RNU4-2 and RNU4-1 in iPSC lines with and without the RNU4-1 n.138G>A variant.** Sanger sequencing of the 3’ regions A. *RNU4-2* and B. *RNU4-1* in representative iPSC lines HEL252.2 (*RNU4-1* WT) and HEL246.2 (*RNU4-1* n.138G>A, heterozygous). The reference sequence is shown above the traces, with the 3' stem-loop indicated: n.127-133 in orange, UAGC tetraloop n.134-137 in blue and n.138-144 in pink. Arrows indicate n.138 in **(A)** *RNU4-1* (G in the wild-type line, G/A in the heterozygous carrier) and the corresponding position in **(B)** *RNU4-2*. RNU4-1 was sequenced with a reverse primer and is shown in gene orientation (5'→3'). RNU4-2 was sequenced with a forward primer and is shown as the reverse complement, so that the gene's 3' end is on the left. The whole *RNU4-1* and *RNU4-2* genes were sequenced in all available iPSC lines with results in **Supplementary Table 2**.
