## Supplementary Figure 2 for "U4 snRNA 3’-stem-loop variants compromise RNA stability and lead to aberrant 3’-end formation"

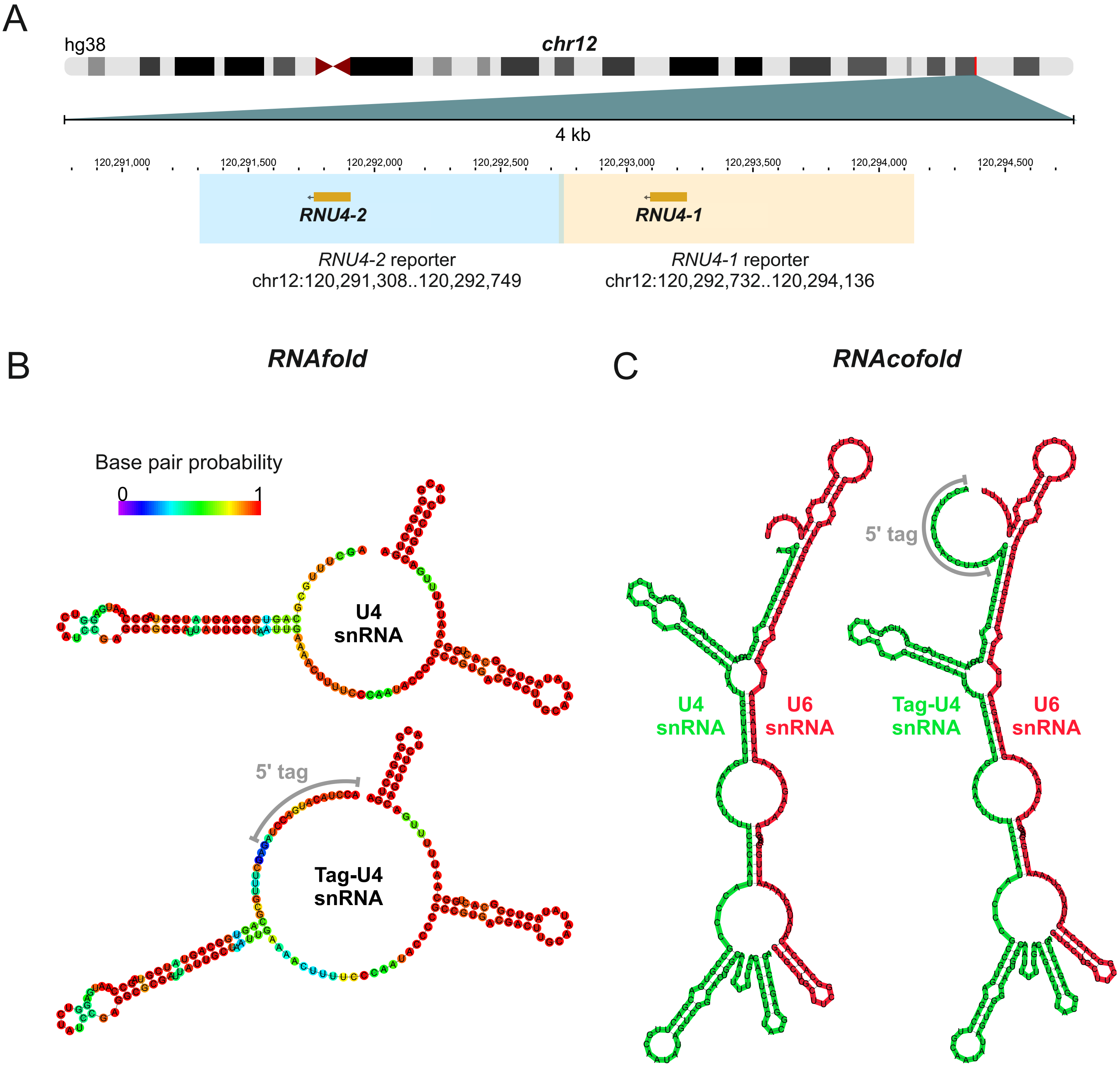



**Supplementary Figure 2. U4 snRNA reporter constructs used in this study. A.** Genomic organization of human *RNU4-1* and *RNU4-2* genes. To create the *RNU4-1* and *RNU4-2* reporter constructs, the highlighted genomic regions were cloned into the pUC19 vector, and optionally a 15-nt sequence tag was added to the 5' end of the snRNA gene. **B.** RNAfold-predicted minimum free energy (MFE) secondary structures of U4 snRNA (top) and Tag-U4 snRNA (bottom). **C.** RNAcofold-predicted MFE secondary structures of the U4/U6 complex with U4 snRNA (left) or Tag-U4 snRNA (right). The 5' tag is predicted to remain single-stranded in the both the free U4 snRNA and the U4/U6 complex.
