## Supplementary Figure 3 for "U4 snRNA 3’-stem-loop variants compromise RNA stability and lead to aberrant 3’-end formation"

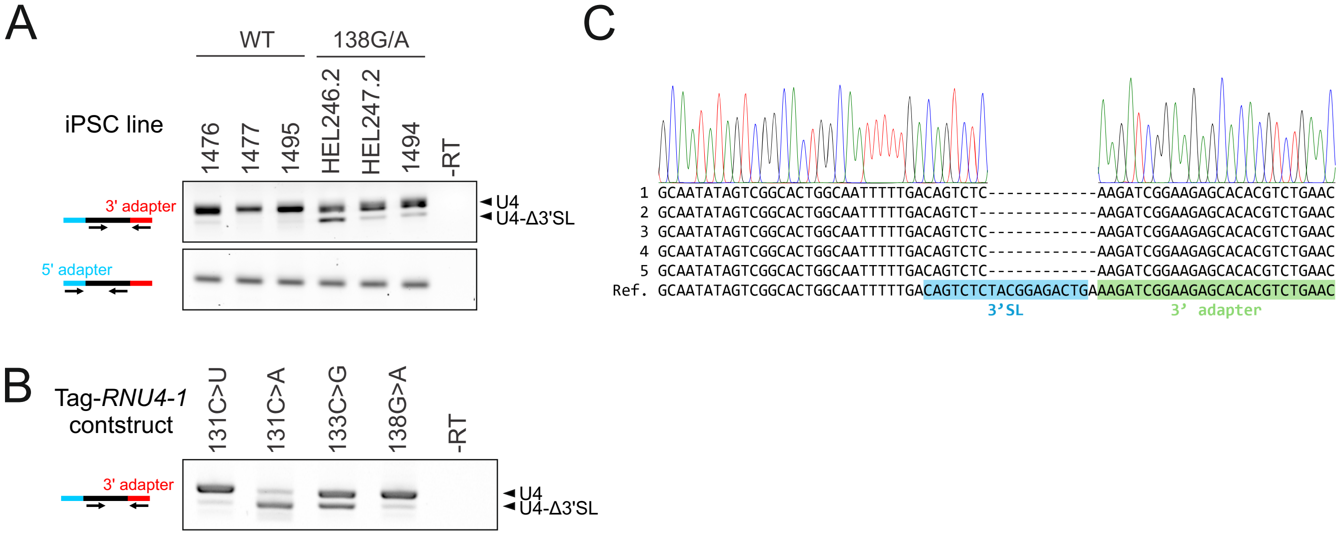


**Supplementary Figure 3. Generation of truncated U4 snRNAs from U4 3' SL variants.** RNA from WT and 138G/A iPSCs **(A)** or HEK293 cells expressing Tag-U4 snRNA mutants with varying ratios of full-length to truncated U4 snRNA **(B)** was subjected to simultaneous reverse transcription and adapter addition using a template-switching reverse transciptase (Induro RT). Subsequently, a second adapter was ligated to the 3' end of the cDNA using Thermostable 5' App DNA/RNA Ligase. RT-PCR was carried out using a 5' or 3' adapter-specific primer and a U4-specific primer as indicated. **C.** Sequencing of the U4-Δ3'SL PCR product from A shows a 12-13 nt deletion in the 3' end of U4 snRNA. The PCR product was subjected to TOPO cloning and plasmid DNA from individual clones was analyzed by Sanger sequencing using a backbone-specific sequencing primer. The sequencing chromatogram from clone 3 is shown.
